# Subvocalization as a cognitive strategy for modulating auditory verbal imagery during MVPA neurofeedback

**DOI:** 10.64898/2026.12.16.772513

**Authors:** Valeria Finelli, Cécile Bordier, Sébastien Szaffarczyk, Pierre Yger, Alexis Melot, David Roman, Olivier Outteryck, Pauline Favre, Charles Laidi, Philippe Domenech, Paul Allen, Renaud Jardri

## Abstract

Auditory verbal imagery (AVI) and subvocalization (SVA) are two related processes involving internally generated speech that recruit overlapping neural substrates. Across two fMRI studies in healthy participants, we investigated whether SVA could be used as a cognitive strategy to voluntarily shift neural activity patterns away from those associated with AVI. To inform the selection of an appropriate SVA strategy, we first examined whether manipulating its characteristics could alter its neural relationship with AVI. In the first study (n=19), representational similarity analysis (RSA) revealed greater AVI–SVA dissimilarity for happy than neutral prosody, whereas speech rate had no significant effect. Building on these findings, participants in the second study (n=20) were encouraged to manipulate the emotional prosody of SVA during multivoxel pattern analysis (MVPA)-based real-time fMRI neurofeedback. Although participants generated activity patterns classified towards SVA, group-level distance to the classifier hyperplane did not significantly improve from early to late training. Nevertheless, complementary offline RSA revealed increased AVI–SVA representational dissimilarity in the inferior frontal gyrus, supplementary motor area, and superior temporal gyrus. Individual neurofeedback learning correlated positively with self-reported confidence during training, whereas pre-training attention or baseline prosody-related neural measures showed no significant association. Together, these findings highlight the potential of SVA to modulate AVI-related neural representations and may provide a basis for investigating whether such modulation could help alleviate auditory verbal hallucinations (AVH).

## Introduction

Auditory verbal imagery (AVI) and subvocalization (SVA) are two related processes involving internally generated speech ^1,2^. While AVI is the individual’s ability to mentally evoke speech in the absence of external auditory stimulation ^1^, SVA can be defined as silent speech production with minimal articulatory movement and no vocal output ^3^. Neuroimaging studies have identified overlapping activation in speech-related regions, including the inferior frontal gyrus, superior temporal gyrus, and supplementary motor area, alongside differences in regional activation ^1,4^. Understanding the neural relationship between these processes may provide insights into how different forms of internal speech are represented in the brain, with implications for both cognitive and clinical neuroscience. In particular, AVI is of interest because of its phenomenological and neural similarities with auditory verbal hallucinations (AVH) ^1,4,5^. SVA has been identified as a natural coping strategy for AVH ^6–8^, potentially acting by competing for shared speech-related neural resources ^9,10^. Together, these observations motivate investigating whether SVA can be used as a cognitive strategy to voluntarily modulate AVI-related neural representations.

Previous studies have shown that manipulating features of inner speech, such as speech rate ^11^ or emotional prosody ^12^, can alter activity in speech-related brain regions. Furthermore, distinct emotional prosodies have been shown to elicit spatial patterns of activity that could be distinguished from each other when using multivariate analyses but not with average regional activation alone ^13^. These findings suggest that manipulating the characteristics of SVA may influence both regional neural activity and spatial patterns of activation in speech-related regions, potentially altering its neural relationship with AVI.

Real-time functional magnetic resonance imaging (fMRI) neurofeedback is a non-invasive technique that enables participants to voluntarily regulate activity in one or more brain regions ^14,15^. Participants pair cognitive strategies with live neural feedback to achieve the desired modulation, potentially leading to behavioural changes and symptom improvements ^16,17^. Previous studies have demonstrated the potential benefits of real-time fMRI neurofeedback in both healthy individuals ^18,19^ and clinical populations ^20–22^.

Selecting a biologically relevant neural target is a key consideration in designing neurofeedback protocols ^23^. Conventional approaches typically provide feedback based on average activity or functional connectivity within/between predefined regions of interest (ROIs) ^24^. More recently, multivariate pattern analysis (MVPA) has enabled the identification of distributed, voxel-wise spatial patterns of brain activity associated with specific cognitive states ^24–26^, leading to the potential distinction between brain states that may not be captured by changes in average regional activity alone ^27,28^. In conjunction with real-time neurofeedback, MVPA allows feedback to reflect how closely a participant’s current brain activity pattern corresponds to a target brain state, enabling participants to train towards or away from that state ^19,29^. Previous studies, primarily conducted in healthy participants, have provided initial evidence that MVPA-based neurofeedback can support the regulation of specific brain states ^18,30,31^. This approach could therefore test whether participants can use SVA to voluntarily shift their brain activity patterns away from those associated with AVI.

Another critical consideration is whether to provide participants with an explicit cognitive strategy to guide self-regulation of brain states ^23^. Although unguided exploration can yield strong self-regulation in some contexts, providing explicit instructions can facilitate neurofeedback learning. The relative benefits of these approaches remain unclear, with very few studies directly comparing them. Providing explicit instructions may introduce expectancy effects and physiological artefacts that influence the neurofeedback signal and behavioural outcomes ^32,33^. Nevertheless, previous work suggests that manipulating the characteristics of inner speech can serve as an explicit neural self-regulation strategy. In a real-time fMRI neurofeedback study, participants who adopted inner speech as a cognitive strategy successfully regulated regional brain activation to target levels by varying its characteristics, including speech rate, complexity, and imagined vocal intensity ^34^. Whether manipulating these characteristics can also be used to regulate distributed patterns of brain activity remains unclear.

Neurofeedback learning also varies considerably across individuals, with a substantial proportion of participants failing to achieve reliable self-regulation ^35,36^, making it difficult to establish significant learning effects across participant groups. Identifying factors associated with this variability is therefore critical for optimising future neurofeedback protocols and informing more individualised training approaches ^37^. Prior research has examined both psychological factors, such as attention or motivation ^38^, as well as baseline neural activity ^37,39^, yet reliable predictors of learning remain elusive ^36,39^. Moreover, because previous research has focused almost exclusively on univariate and connectivity-based approaches, the behavioural and neural correlates of learning in MVPA-based neurofeedback remain largely unexplored.

Here, we aimed to investigate whether SVA could be used as a cognitive strategy to voluntarily shift neural activity patterns away from those associated with AVI using MVPA-based real-time fMRI neurofeedback. To inform the selection of an appropriate SVA strategy, we first investigated whether manipulating its characteristics could alter its neural relationship with AVI. In Study #1, 19 healthy participants performed AVI and SVA during an fMRI task, with four SVA conditions independently manipulating emotional prosody (*Happy vs. Neutral*) and speech rate (*Fast vs. Slow*). We used *Representational Similarity Analysis* (RSA) to assess the neural dissimilarity between AVI and each SVA condition within regions previously implicated in both AVI and SVA, i.e., the inferior frontal gyrus (IFG), supplementary motor area (SMA), and superior temporal gyrus (STG). Results showed significantly greater AVI–SVA representational dissimilarity for happy compared with neutral prosody, whereas speech rate had no significant effect, suggesting that modulating SVA prosodic characteristics could alter its neural relationship with AVI.

Study #2 investigated whether 20 new participants could learn to use SVA to shift their brain activity patterns away from those associated with AVI across six runs of MVPA-based real-time fMRI neurofeedback. Based on the results of Study #1, participants were encouraged to manipulate the emotional prosody of SVA, rather than its speech rate, during neurofeedback. We also explored whether individual differences in neurofeedback learning were associated with pre-training attentional performance, self-reported confidence during neurofeedback, and baseline neural responses to emotional prosody, assessed using both regional activation and representational dissimilarity. While distance to the classifier hyperplane did not significantly change from early to late training, complementary RSA analyses revealed an increase in dissimilarity between the neural activity patterns associated with AVI and SVA across all ROIs. Furthermore, individual neurofeedback learning correlated positively with self-reported confidence during neurofeedback, whereas measures of pre-training attentional performance and neural activity showed no significant associations. Together, these findings highlight the potential of SVA to modulate AVI-related neural representations.

## Results

### Study #1 - Effects of SVA modulations on AVI–SVA dissimilarity

To investigate whether modulating SVA characteristics alters its neural relationship with AVI, we acquired fMRI data from 19 participants performing AVI alongside four SVA conditions varying in emotional prosody (*Happy vs. Neutral*) and speech rate (*Fast vs. Slow*). We first examined whether AVI and SVA engaged common brain regions by generating a probabilistic activation map, which revealed substantial spatial overlap in task-related activation across conditions (**Figure 1a**).

**Figure 1.**
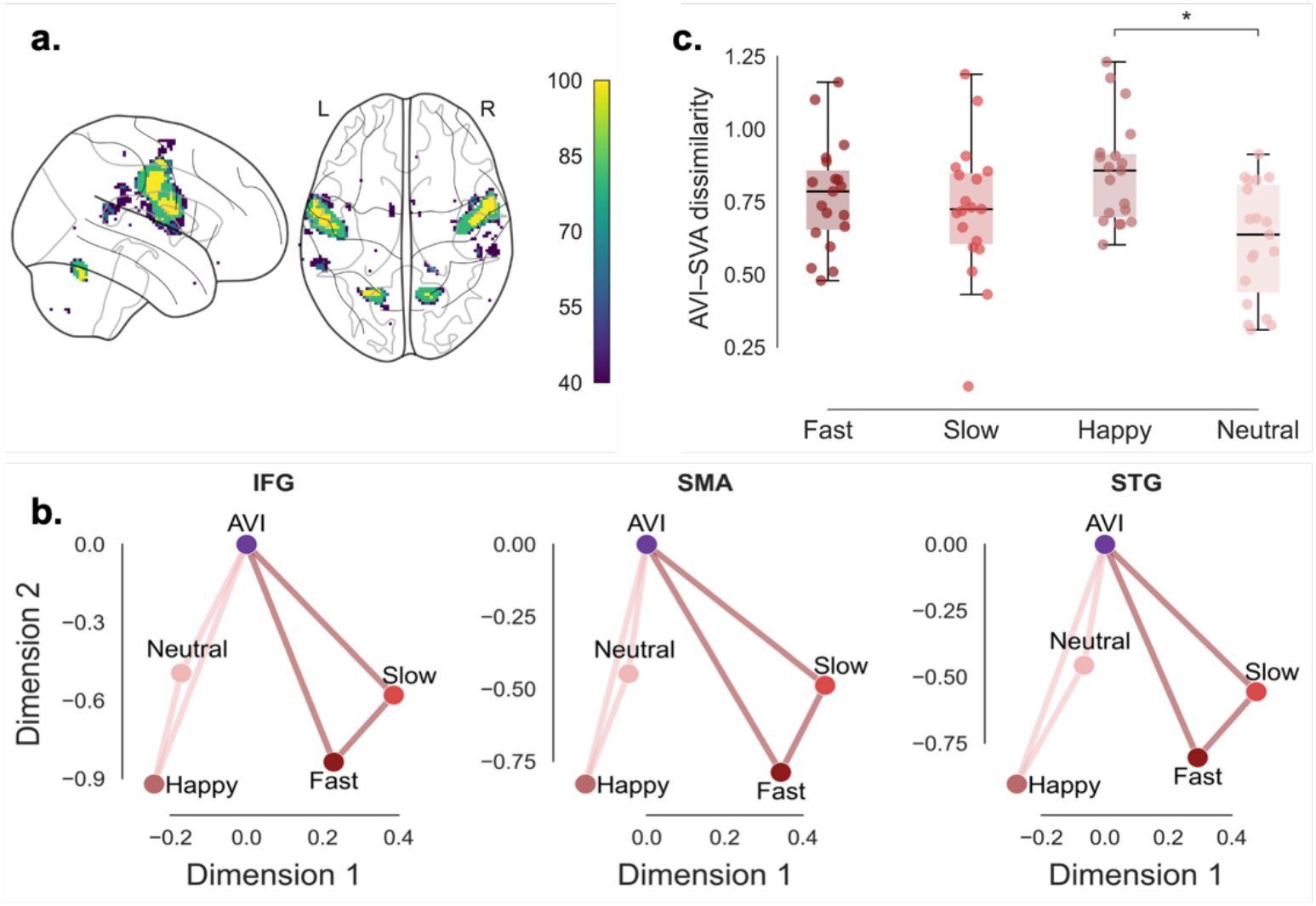
Neural representations of auditory verbal imagery (AVI) and subvocalization (SVA). **(a)** Probabilistic activation map showing the spatial overlap in task-related activation across AVI and SVA conditions. Values indicate the percentage of activation maps showing activation at each voxel; only voxels with at least 40% overlap are displayed. **(b)** Multidimensional scaling visualization of the group-average representational structure of AVI and the four SVA conditions within the inferior frontal gyrus (IFG), supplementary motor area (SMA), and superior temporal gyrus (STG). **(c)** AVI–SVA representational dissimilarity (calculated as correlation distance, d = 1 − r) across SVA conditions, averaged across all ROIs within each participant for visualization. Each point represents one participant. The asterisk indicates a significant *Happy vs. Neutral* contrast averaged across ROIs (p < .05). ROI-level descriptive statistics are reported in **Supplementary Table S1**.

We then tested whether variations in SVA characteristics could alter multivoxel activity patterns relative to AVI within shared speech-related regions. We used RSA to quantify neural dissimilarity between AVI and each SVA condition across three bilateral ROIs: IFG, SMA, and STG. Dissimilarity was quantified using correlation distance (d = 1 − r), with higher values indicating less similar multivoxel activity patterns. The representational geometry of the five conditions within each ROI is presented in **Figure 1b**. A linear mixed-effects model was used to assess the effects of emotional prosody, speech rate, and ROIs on AVI–SVA representational dissimilarity, as well as whether the effects of prosody and speech rate differed across ROIs. AVI–SVA representational dissimilarity was greater for *Happy* than *Neutral* SVA (**β = 0.239, SE = 0.038, z = 6.38, p_uncorr_ < .001**), whereas speech-rate had no significant effect (β = 0.047, SE = 0.038, z = 1.24, p_uncorr_ = .214; **Figure 1c**). Neither the main effect of ROI (χ² (2) = 3.36, p_uncorr_ = .186), nor interactions of ROI and prosody (χ² (2) = 2.07, p_uncorr_ = .355) or speech rate (χ² (2) = 0.83, p = .659) reached significance. ROI-level descriptive statistics, planned contrasts and joint Wald test results are reported in **Supplementary Tables S1** and **S2**, respectively. Together, these findings indicate that, despite substantial spatial overlap in task-related activation, the neural distinction between AVI and SVA can be modulated by the emotional prosody of SVA.

### Study #2 - SVA-based real-time fMRI neurofeedback

#### Classifier-based neurofeedback performance

We next investigated whether participants could use SVA to voluntarily shift their brain activity patterns away from those associated with AVI. Twenty healthy participants completed six real-time fMRI neurofeedback runs across two sessions, following VR and MRI training (**Figure 2a**). Feedback scores were derived from the signed hyperplane distance of a multivoxel classifier trained to distinguish AVI from SVA. This measure reflects the position of a multivoxel activity pattern relative to the classifier’s decision boundary along its discriminative axis, with higher feedback scores indicating stronger classification towards SVA. Each run comprised three AVI trials, with instructions to minimise visual feedback, followed by five SVA trials, with instructions to maximise visual feedback (**Figure 2c**). We assessed learning by comparing SVA feedback scores between early (Runs 1–2) and late (Runs 5–6) training. Fifty SVA trials (8.3%) were excluded because they did not meet the online electromyographic (EMG)-based compliance criterion (**Figure 2e**). Neurofeedback performance across the six runs is shown in **Figure 3a**, with run-level descriptive statistics and full early-to-late comparisons reported in **Supplementary Table S3**. There was no evidence of improvement in neurofeedback performance from early (M = 0.313, SD = 0.231) to late (M = 0.300, SD = 0.254) training (Δ = −0.013, 95% CI [−0.115, 0.089], t (19) = −0.27, p_uncorr_ = .793, d_z_ = −0.06). Thus, although participants generated activity patterns classified towards SVA on average, there was no evidence of improved regulation of the targeted neurofeedback signal over training.

**Figure 2.**
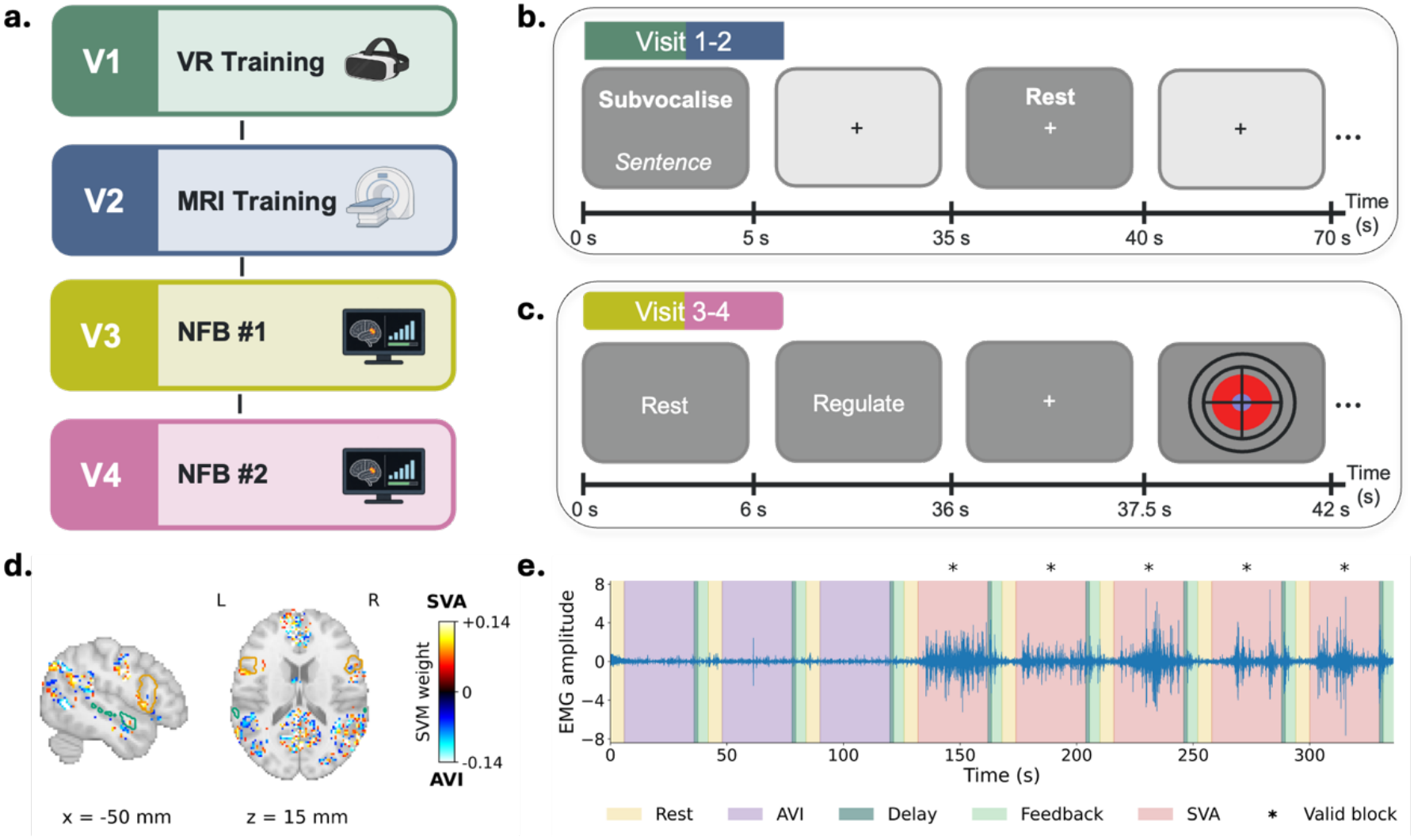
Experimental design and implementation of subvocalization (SVA)-based real-time fMRI neurofeedback. **(a)** Overview of the four experimental visits, comprising VR training, MRI training, and two neurofeedback sessions. **(b)** Structure of the AVI and SVA training runs performed during VR and MRI training, showing alternating task and rest blocks, each preceded by a 5 s instruction period. **(c)** Structure of a neurofeedback trial, showing the rest, regulation, delay, and feedback periods. **(d)** Representative axial slices of the SVM classifier weight map, with positive and negative weights corresponding to SVA and AVI, respectively. **(e)** Example EMG recording during a neurofeedback run, showing the experimental conditions and SVA blocks identified as valid based on the EMG compliance criterion (asterisks).

**Figure 3.**
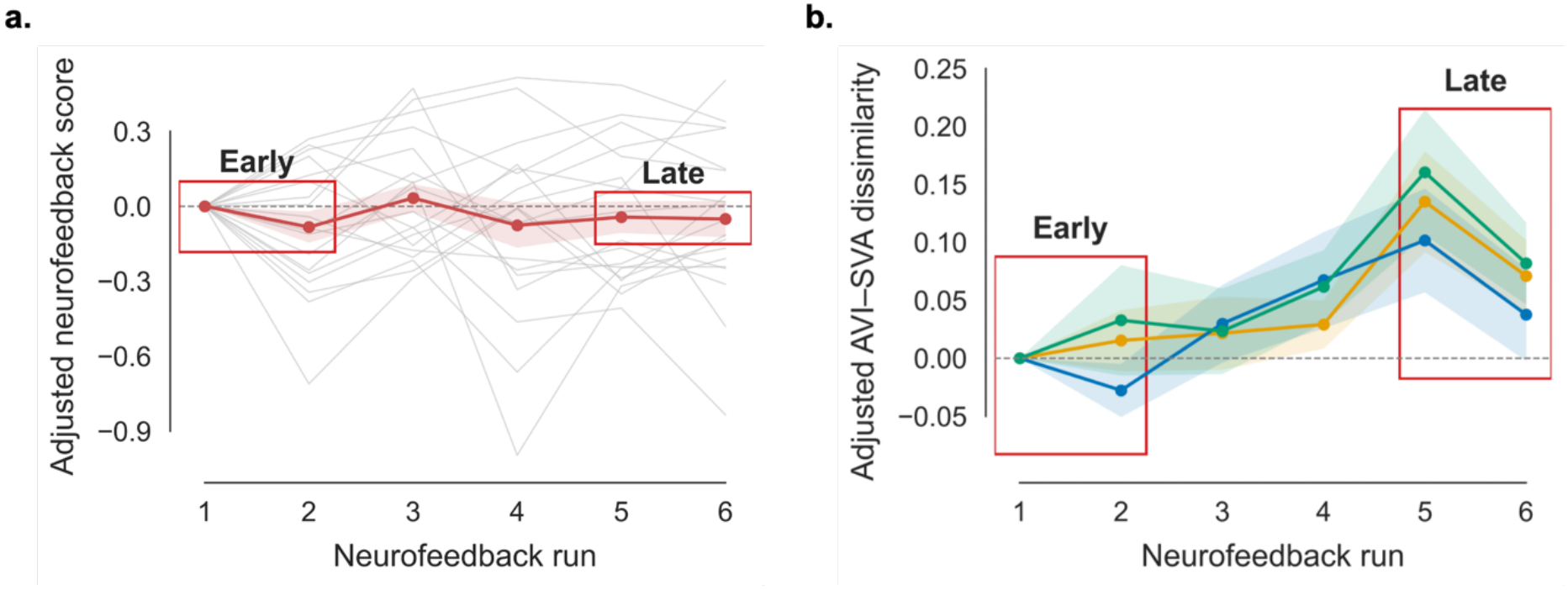
Neural measures across neurofeedback training. **(a)** Mean neurofeedback scores across the six SVA neurofeedback runs derived from the signed AVI–SVA classifier hyperplane distance. For visualisation, scores were baseline-adjusted by subtracting each participant’s Run 1 score from their scores in all runs. Grey lines show individual participant trajectories, and the red line shows the group mean ± SEM. **(b)** AVI–SVA representational dissimilarity (calculated as correlation distance, d = 1 − r) across the six neurofeedback runs in the inferior frontal gyrus (IFG; orange), supplementary motor area (SMA; blue), and superior temporal gyrus (STG; green). For visualisation, scores were baseline-adjusted by subtracting each participant’s Run 1 score from their scores in all runs, separately for each ROI. Lines show group means ± SEM. Red boxes indicate the early (Runs 1–2) and late (Runs 5–6) training phases used for statistical comparison.

#### Representational similarity analysis

We then used RSA as a complementary measure to investigate whether AVI and SVA neural representations became more distinct over neurofeedback training, without relying on the classifier’s decision boundary. We compared AVI–SVA representational dissimilarity (calculated as correlation distance, d = 1 − r) between early (Runs 1–2) to late (Runs 5–6) training, focusing on the same bilateral IFG, SMA, and STG ROIs as in Study #1. AVI–SVA dissimilarity across the six neurofeedback runs is shown in **Figure 3b**, with individual participant trajectories shown separately for each ROI in **Supplementary Figure S1**. Two participants lacked retained early runs and were therefore excluded from this comparison, resulting in a sample of 18 participants. AVI-SVA representational dissimilarity increased significantly from early to late training in all three ROIs: IFG (**Δ = 0.095, t (17) = 3.08, p_Holm_ = .020, d_z_ = 0.73**), SMA (**Δ = 0.087, t (17) = 2.54, p_Holm_ = .034, d_z_ = 0.60**), and STG (**Δ = 0.105, t (17) = 2.65, p_Holm_ = .034, d_z_ = 0.62**). Run-level descriptive statistics and full early-to-late comparisons are reported in **Supplementary Table S4**.

To assess whether the divergence between classifier-based and RSA findings could be explained by differences in spatial coverage, we conducted a sensitivity analysis restricting RSA to the AVI–SVA classifier mask, which showed a similar increase in representational dissimilarity between early and late training (**Δ = 0.110, t (17) = 3.54, p_uncorr_ = .003, d_z_ = 0.83**; **Supplementary Figure S2**). Together, these findings indicate that AVI and SVA neural representations became more distinct over neurofeedback training, despite the absence of significant improvement in classifier-based performance.

#### Control Analyses

Given the decline in classifier accuracy across successive participants, we examined whether inter-individual differences in classifier accuracy could account for changes in either neural measure. Post-hoc analyses showed no significant associations between participant-specific classifier accuracy and early-to-late changes in hyperplane distance or AVI–SVA representational dissimilarity in any ROI (all p_Holm_ ≥ .321; **Supplementary Table S5**).

Moreover, to assess whether the observed increase in AVI–SVA representational dissimilarity could reflect motion-related signal degradation over training, we examined changes in head motion using mean framewise displacement (FD) as a proxy for motion-related signal quality. Mean framewise displacement did not change significantly across neurofeedback runs (β = −0.001, z = −0.373, p = .709). Furthermore, individual FD slopes across runs were not significantly correlated with AVI-SVA dissimilarity slopes in any ROI (all p_Holm_ ≥ .382; **Supplementary Table S6**). These findings provide no evidence that signal degradation accounted for the observed increase in AVI–SVA representational dissimilarity.

We also examined whether differences in task compliance between early and late training could have influenced the early-to-late comparisons. EMG-based trial exclusions were more frequent during *Early* than *Late* training (12.0% vs. 3.5%), with two participants accounting for 75% of Early exclusions. After excluding these two participants, exclusion rates were comparable between *Early* and *Late* training (3.3% vs. 3.9%; **Supplementary Table S7**). These participants were already excluded from the main RSA analysis, while a sensitivity analysis excluding them from the hyperplane distance comparison yielded similar results to the original analysis (Δ = .005, 95% CI [−.105, .116], t (17) = .101, p_uncorr_ = .921).

#### Behavioural and neural correlates of neurofeedback learning

We further explored whether individual neurofeedback learning, quantified as the slope of hyperplane distance feedback scores across all six runs, was associated with behavioural and neural measures. We first examined the association between neurofeedback learning and attentional performance assessed before training. This association was positive but did not reach statistical significance (r = .423, p_uncorr_ = .063; **Figure 4a**). We also investigated whether participants’ perceived ability to regulate the feedback was associated with neurofeedback learning. Self-reported confidence was derived from ratings of: (i) *strategy usefulness*, and (ii) *perceived ease of modulating the feedback*. Neurofeedback learning correlated positively with confidence (**r = .583, p_uncorr_ = .007**). To further explore whether neurofeedback trajectories differed according to attention or confidence levels, we conducted exploratory mean-split analyses comparing participants with higher/lower attention or confidence scores. Neither analysis revealed a significant run × group interaction (both p_uncorr_ > .05; **Supplementary Figure S3**).

**Figure 4.**
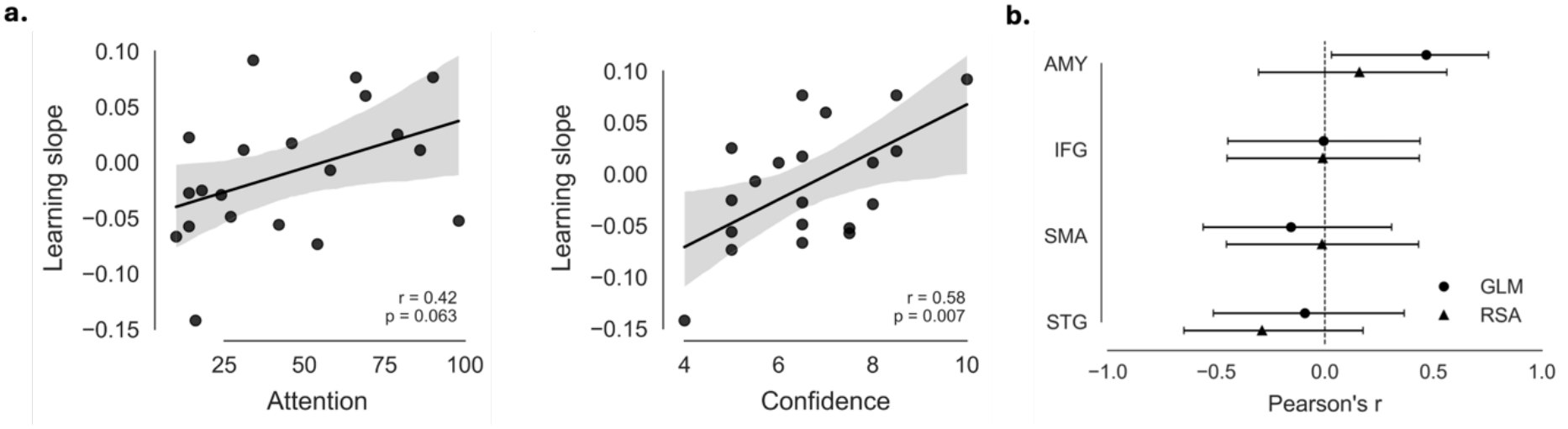
Behavioural and neural correlates of neurofeedback learning. **(a)** Associations between neurofeedback learning and behavioural measures of attentional performance (left) and confidence (right) during neurofeedback. Each point represents one participant, and lines show linear regression fits with 95% confidence intervals. **(b)** Associations between neurofeedback learning and neural measures derived from the MRI training session. GLM-based measures correspond to the Happy–Neutral difference in task-related activation, and RSA-based measures to Happy–Neutral representational dissimilarity within the amygdala (AMY), inferior frontal gyrus (IFG), supplementary motor area (SMA), and superior temporal gyrus (STG). Points represent Pearson’s correlation coefficients, with horizontal lines indicating 95% confidence intervals.

To further explore potential sources of inter-individual variability in neurofeedback learning, we examined its associations with CAIS, SPQ, LSHS, and fNART scores. None of these correlations reached statistical significance after Holm correction (p_Holm_ ≥ .275; **Supplementary Table S8**).

We then examined whether pre-neurofeedback neural activity measures were associated with subsequent neurofeedback learning. Given the findings of Study #1 and the use of emotional prosody as a SVA strategy during neurofeedback, we focused on individual differences in prosody-related neural responses before training. We specifically looked at baseline *Happy vs. Neutral* SVA activation contrasts using general linear model (GLM) estimates, as well as their representational dissimilarity using RSA. Analyses were performed within the same bilateral IFG, SMA, STG ROIs, as well as the bilateral amygdala, which was included given its role in emotional processing ^40^. Although the *Happy vs. Neutral* activation difference in the amygdala was positively associated with neurofeedback learning (**r = .467, p_uncorr_ = .038**), this association did not survive Holm correction (p_Holm_ = .151), and none of the other neural measures showed significant associations with learning (**Figure 4b**; **Supplementary Table S9**).

To assess the robustness of these associations to inter-individual differences in the goodness of fit of learning slopes (R²), we conducted sensitivity analyses controlling for R². These analyses yielded similar results, with a significant association for confidence (**r_partial_ = .582, p_uncorr_ = .009**), but not for attention (r_partial_ = .428, p_uncorr_ = .068) or any of the neural measures (**Supplementary Table S10).** Overall, individual neurofeedback learning was positively associated with self-reported confidence during training, whereas no significant associations were identified with pre-training attentional performance or prosody-related neural measures.

## Discussion

In this work, we investigated whether subvocalization (SVA) could be used as a cognitive strategy to voluntarily shift neural activity patterns away from those associated with auditory verbal imagery (AVI) using MVPA-based real-time fMRI neurofeedback. In Study #1, we found significantly greater AVI–SVA representational dissimilarity for happy compared with neutral prosody, whereas speech rate had no significant effect. Based on these findings, participants in Study #2 were encouraged to manipulate the emotional prosody of SVA during neurofeedback training. While distance to the classifier hyperplane did not significantly change from early to late training, RSA analyses revealed that AVI–SVA representational dissimilarity increased across key regions of the AVI network.

The results of Study #1 demonstrate that variations in specific SVA characteristics shape its neural relationship with AVI. We notably found greater AVI–SVA representational dissimilarity for happy compared with neutral prosody, aligning with previous evidence that emotional prosody can modulate activity in core speech and affective regions, including the IFG and STG ^41,42^. These results also complement previous findings showing that emotional prosody in perceived speech could be decoded from multivoxel activity patterns in bilateral voice-sensitive regions, even when averaged activation levels failed to discriminate between them ^13^. This suggests that affective modulation alters the distributed spatial geometry of speech representations. In contrast, speech-rate had no significant effect on AVI–SVA dissimilarity. While previous studies have reported changes in frontal and temporal activation associated with increasing speech-rate during inner or whispered speech ^11,43^, these findings are not necessarily contradictory, as differences in average regional activation do not directly imply differences in multivoxel representational dissimilarity ^27^.

During neurofeedback training in Study #2, participants consistently generated brain activity patterns classified towards SVA, yet showed no significant improvement in hyperplane distance across runs. This finding mirrors the mixed results across the MVPA-based neurofeedback literature. While several studies reported progressive gain in classification performance ^18,44,45^, others found null group-effects or condition-specific outcomes ^46–48^, reflecting substantial heterogeneity across targeted brain states, cognitive tasks, and neurofeedback protocols ^26^. One methodological feature of our study that may have tempered group-level learning is the cumulative updating of the classifier across participants, which led to a gradual decline in decoder accuracy across successive participants. Although decoder performance is a known determinant of successful neurofeedback ^25,49,50^, our minimum classification accuracy (i.e., 72.36%) remained well in the range of successful accuracies reported in previous MVPA-based neurofeedback studies ^18,51–53^. Additional post-hoc analyses found no significant associations between classifier accuracy and early-to-late changes in hyperplane distance or AVI–SVA representational dissimilarity (**Supplementary Table S5**), providing no evidence that inter-individual variations in classifier accuracy were associated with early-to-late changes in either measure.

Despite stable hyperplane distances, *Representational Similarity Analysis* (RSA) did reveal a significant increase in AVI–SVA representational dissimilarity from early to late neurofeedback training across the IFG, SMA, and STG. This increase may partly reflect participants’ use of emotional prosody variations, which increased AVI–SVA dissimilarity (as demonstrated in Study #1). Furthermore, the descriptive decrease in dissimilarity during the final run highlights the need for longer training protocols to better characterise the temporal evolution of these representational shifts and determine whether they are sustained over time or reflect transient fluctuations, potentially related to fatigue ^26^.

It is unclear why the increase in offline AVI–SVA representational dissimilarity was not accompanied by an improvement in online classifier hyperplane distance. This divergence may reflect fundamental differences in what each metric captures ^54^. Specifically, hyperplane distance quantifies the position of an activity pattern relative to the decision boundary learned by the classifier ^55^, in other words, the SVM projects multivoxel activity onto a single discriminative axis perpendicular to the decision hyperplane separating AVI and SVA brain states. Neural patterns can therefore diverge substantially along dimensions orthogonal to the classifier’s discriminative axis without altering hyperplane distance ^56^. By contrast, RSA measures the dissimilarity between condition-specific activity patterns by evaluating the full multivoxel correlation structure across conditions ^56^. In doing so, RSA can detect differences between these patterns even when their hyperplane distances remain unchanged ^57^. These two approaches also differ in how they account for inter-individual variability. While the SVM classifier was trained using data from multiple participants (requiring common voxel-level correspondence), RSA was computed within-subject, preserving individual-specific spatial topography ^58,59^. Because the RSA increase persisted when restricted to the classifier mask (see **Supplementary Figure S2)**, differences in spatial coverage alone cannot explain this dissociation. Additional control analyses found no significant increase in head motion across runs (used here as a proxy for potential signal-to-noise (SNR) change over time), and no significant associations between changes in head-motion and RSA dissimilarity (**Supplementary Table S6**). This suggests that motion-related signal degradation is unlikely to account for the observed increase in AVI-SVA dissimilarity. Additional analyses of EMG-based trial exclusions confirmed comparable exclusion rates between early and late training in the retained RSA sample, while excluding the two participants with disproportionately high early exclusion rates did not alter the hyperplane distance results (**Supplementary Table S7**), suggesting that differential trial exclusions are unlikely to account for the observed findings. Taken together, these observations suggest that the RSA increase may reflect changes in multivoxel activity patterns along dimensions that were not captured by the classifier’s discriminative axis. Directly feeding back representational dissimilarity, an emerging approach termed “semantic neurofeedback” ^60–62^, may therefore offer an alternative closed-loop signal for targeting AVI–SVA network dynamics.

In our exploratory analyses of individual differences in learning, self-reported confidence during neurofeedback training correlated positively with hyperplane distance improvement, consistent with previous findings linking self-efficacy to neurofeedback success ^63^. This suggests that participants’ subjective perceptions of their ability to regulate neural activity were associated with neurofeedback learning. However, confidence in our study reflected “perceived strategy usefulness” and “ease of feedback regulation”, making it difficult to establish the direction of this association. Greater perceived control may facilitate regulation, but successful regulation may also increase participants’ confidence. As confidence was assessed during training, its ability to predict subsequent learning could not be determined. In contrast, pretraining phasic alertness (i.e., attention capacity) could potentially serve as a predictor of neurofeedback learning, given previous evidence suggesting that attentional factors may influence neurofeedback learning ^38^. However, although its association with learning was positive, it did not reach statistical significance in our sample.

Regarding neural correlates, neither pre-training prosody-related activation differences nor baseline representational dissimilarity were significantly associated with improvement after multiple-comparisons correction. Previous research has identified pretraining neural activity as a potentially relevant predictor ^37^, although a large-scale meta-analysis found no significant overall association between pre-training activity and neurofeedback learning ^39^. Our study extends the investigation of neural correlates of learning to MVPA-based neurofeedback, although no significant associations were identified for the prosody-related measures examined here. Future studies could investigate alternative pre-training neural predictors and assess their associations with learning across larger samples.

Some limitations should be considered when interpreting these findings. The absence of a control condition prevents us from determining whether the increase in AVI–SVA representational dissimilarity was specifically related to closed-loop neurofeedback learning or may have resulted from repeated SVA practice. As highlighted in previous methodological and systematic reviews, appropriate control conditions remain important for interpreting neurofeedback outcomes ^26,64^. Future studies should therefore incorporate practice-only control condition to assess changes associated with repeated performance, or sham feedback to distinguish feedback-specific effects from those associated with non-contingent feedback. In addition, given the pilot nature of Study #2, the relatively small sample size limited statistical power for the exploratory analyses of individual differences in neurofeedback learning, highlighting the need for larger studies to assess the reliability of the observed behavioural and neural associations.

Reversely, an important methodological strength of our protocol was the use of MRI-compatible lip EMG to objectively monitor SVA task compliance, allowing us to identify and exclude trials that did not meet the predefined criterion. Such physiological monitoring could be particularly valuable in future clinical applications, where difficulties maintaining task engagement may complicate the interpretation of neurofeedback outcomes. By providing an objective measure of articulatory compliance, this approach could help distinguish insufficient task performance from difficulties in neural self-regulation.

In sum, this preliminary work highlights the potential of SVA to modulate AVI-related neural representations. Specifically, AVI–SVA representational dissimilarity varied with the emotional prosody of SVA and increased across neurofeedback training. While voluntary auditory imagery and involuntary hallucinations may differ in their underlying processes ^65^, their shared perisylvian architecture provides a rationale for investigating SVA-based representational modulation in the context of AVH. Given that SVA is already used as a coping strategy for AVH, neurofeedback could potentially reinforce this strategy by giving individuals feedback on its neural effects ^66–68^. Future studies should investigate whether modulating the characteristics of SVA can influence AVH-related neural representations, and whether such modulation is associated with reductions in AVH severity.

### Methods Study #1 Participants

Twenty healthy participants were recruited. One participant was excluded due to excessive head motion across both functional runs, resulting in a final sample of 19 participants (mean age = 27 years, SD = 6.5, range = 20–46 years; 16 females; 16 right-handed, assessed using the *Edinburgh Handedness Inventory*). Eligibility criteria included an age between 18 and 60 years, native or fluent French proficiency, and normal or corrected-to-normal vision. Exclusion criteria were: major medical, neurological or psychiatric conditions, a history of head trauma, active substance abuse, contraindications to MRI scanning, pregnancy, and facial hair preventing adequate EMG electrode placement. All participants provided written informed consent. The study received ethical clearance from the *Comité de Protection des Personnes Nord-Ouest III*, France. Participants did not receive financial compensation.

#### Experimental Design and Procedure

Participants completed two sessions: a screening/training visit, and an MRI examination. During the first session, participants provided demographic information and medical and psychiatric history and completed the *Clarity of Auditory Imagery Scale* (CAIS) ^69^, *Schizotypal Personality Questionnaire* (SPQ) ^70^, *Launay–Slade Hallucination Scale* (LSHS) ^71^, and *French National Adult Reading Test* (fNART) ^72^. Participants also completed a computerized cognitive assessment using the *Test of Attentional Performance* (TAP, version 2.3.1) ^73^, comprising phasic alertness, cognitive flexibility, Go/No-Go, and 2-back working memory tasks. They then completed one full training run of the experimental task while lying down in a virtual-reality (VR) MRI scanner simulator, including scanner noise, to familiarise themselves with the task under near-realistic conditions. During the second session, participants underwent a T1-weighted anatomical scan, followed by two functional MRI runs of the experimental task, presented using PsychoPy (version 2023.1.2) ^74^, with visual stimuli viewed through a mirror mounted on the head coil. EMG activity was recorded from the upper lip during both sessions to monitor task compliance but was not further analysed due to insufficient data quality.

#### Experimental Task

Each functional run comprised 20 x 30 s blocks alternating between SVA or AVI, and rest or white-noise blocks in a pseudorandomized order, each preceded by a 3 s countdown. SVA and AVI blocks also included a 5 s instruction screen displaying the condition and sentence to be produced, which was absent for rest and white-noise blocks.

During SVA, participants silently produced the sentence with minimal articulatory movement, similar to whispering. The SVA task included two emotional prosody conditions (*Happy vs. Neutral*) and two speech-rate conditions (S*low vs. Fast*), manipulated separately. For the slow- and fast-rate conditions, a visual pacing cue was presented during the first 10 s of the block. Participants subvocalised one word per cue and maintained the rate thereafter, corresponding to target rates of 1 word/s and 2 words/s, respectively. During AVI, participants imagined someone else speaking the sentence without producing overt speech or articulatory movement. During rest and white-noise blocks, participants fixated a white cross and remained still, with white noise additionally presented in the latter condition.

Sentences were selected from a set of 15 phonetically balanced, positively valenced French phrases, with condition–sentence pairings randomized once and held constant across participants. Each run comprised five rest, five white-noise, eight SVA (two per condition), and two AVI blocks. Two fixed block-order sequences were used across runs, with the same order for all participants.

#### MRI Data Acquisition and Preprocessing

MRI data were acquired using a 3T Philips Achieva MRI scanner (Philips Healthcare, Best, The Netherlands) with a 32-channel head coil at CHU Lille, Salengro hospital, France.

High-resolution T1-weighted anatomical images were acquired using a 3D turbo field echo (TFE) sequence (TR = 8 ms; TE = 3.7 ms; flip angle = 8°; acquisition voxel size = 1×1×1 mm³; reconstructed voxel size = 0.94×0.94×0.50 mm³). Functional MRI data were acquired over two runs using a T2*-weighted echo-planar imaging (EPI) sequence (472 volumes per run; TR = 1500 ms; TE = 30 ms; flip angle = 52°; acquisition matrix = 64 × 64; voxel size = 3.375 × 3.375 × 3 mm³; SENSE acceleration factor = 1.5; multiband acceleration factor = 4).

Anatomical and functional MRI data were pre-processed using fMRIPrep (version 25.2.3) ^75^. Anatomical images were corrected for intensity non-uniformity, skull-stripped, segmented, and normalised to MNI152NLin2009cAsym space. Functional preprocessing included motion correction, co-registration to the anatomical image, and spatial normalisation. Framewise displacement (FD), DVARS, and motion-outlier regressors were estimated for each functional run. Quality assessment identified three functional runs with excessive head motion and particularly high proportions of motion-outlier volumes. This resulted in the exclusion of one participant (32.2% and 45.1% motion outlier volumes in the two runs, respectively), and one additional functional run from another participant (40.0% motion outlier volumes). One functional run was interrupted due to a technical problem, resulting in 334 rather than 472 acquired volumes. This run was retained as all experimental conditions were represented.

Pre-processed functional images were subsequently imported into BrainVoyager (version 24.2; Brain Innovation, Maastricht, the Netherlands) ^76^ for additional preprocessing and subsequent statistical analyses. Images were spatially smoothed using a 5-mm FWHM Gaussian kernel. Linear trends were removed, and high-pass filtering was performed using a Fourier basis set with a cutoff of three sine/cosine cycles per run.

## Data Analysis

### Task-Related Activation

Subject-level GLMs were first estimated to obtain condition-specific activation estimates for each participant. These estimates were then entered into a group-level random-effects analysis to generate activation maps for AVI and each SVA condition relative to rest, with FDR correction at q = .05. To assess spatial overlap in task-related activation across conditions, the five thresholded maps were combined into a probabilistic activation map representing the percentage of conditions active per voxel.

### Representational Similarity Analysis

For each participant and run, a GLM was estimated in BrainVoyager using task predictors convolved with a canonical haemodynamic response function, together with six head-motion parameters and motion-outlier regressors derived from fMRIPrep as nuisance regressors. GLMs were restricted to participant-specific grey-matter masks generated using BrainVoyager’s segmentation tools and manually checked for coverage. Condition-specific t-maps were generated for each run and used for RSA.

RSA was performed within bilateral inferior frontal gyrus (IFG; pars opercularis), supplementary motor area (SMA; Juxtapositional Lobule Cortex), and superior temporal gyrus (STG; anterior and posterior divisions combined) ROIs defined using the Harvard–Oxford Cortical Structural Atlas thresholded at 25% probability ^77^. Within each ROI and run, representational dissimilarity between conditions was calculated as correlation distance (d = 1 − r) between their multivoxel activity patterns.

Representational dissimilarity between AVI and each SVA condition was averaged across available runs (excluding rest and white-noise conditions) and analysed in Python (version 3.11.8) using a linear mixed-effects model with participant random intercepts. SVA condition (Happy, Neutral, Fast, Slow), ROI (IFG, SMA, STG), and their interaction were included as fixed-effects. Planned contrasts assessed the effects of emotional prosody (*Happy vs. Neutral*) and speech-rate (*Fast vs. Slow*), averaged across ROIs, as well as whether these effects differed across ROIs. The overall effect of ROI and its interactions with emotional prosody and speech-rate were assessed using joint Wald tests. For visualisation, representational dissimilarity matrices were averaged across participants within each ROI and projected into two dimensions using metric multidimensional scaling (MDS).

### Study #2

#### Participants

Twenty-one healthy participants were recruited for this pilot study. One did not attend the MRI session, leaving 20 participants for final analyses (mean age = 24 years, SD = 3.7, range = 20–33 years; 15 females; 18 right-handed, assessed using the *Edinburgh Handedness Inventory*). Inclusion and exclusion criteria matched Study #1. All participants provided written informed consent. The study received ethical clearance from the *Comité de Protection des Personnes Nord-Ouest III*, France. Participants received €80 upon completion of the study.

#### Overall Experimental Design

The experiment consisted of four sessions: (i) a VR training session, (ii) an MRI training session, and (iii, iv) two neurofeedback sessions (**Figure 2a**). During the first session, participants completed the same demographic and clinical assessments, questionnaires, and cognitive tasks as in Study #1, followed by VR training to familiarise themselves with the experimental tasks. The second session comprised MRI training, followed by neurofeedback training during the third and fourth sessions. The VR and MRI training sessions occurred within one week of each other, and the first neurofeedback session was conducted approximately one week after MRI training. The two neurofeedback sessions were conducted on consecutive days. Upper-lip EMG was recorded during VR, MRI training, and neurofeedback sessions to monitor task compliance, as previous research has demonstrated that surface EMG can detect articulatory muscle activity associated with subvocal speech ^3,78^.

#### VR and MRI Training Task

Both training sessions included separate AVI, SVA, and a third experimental condition (meditation) that is not reported in the present study. AVI and SVA followed Study #1 procedures, with each block comprising a 5 s sentence presentation followed by 30 s of the respective condition (**Figure 2b**). The AVI and SVA runs comprised two and six task blocks, respectively, each alternating with an equal number of rest blocks. Based on Study 1 results, only the prosody manipulation was retained for SVA, with three happy- and three neutral-prosody blocks.

During VR training, participants performed the task while lying down in a simulated MRI environment with scanner noise. During MRI training, the task was presented using PsychoPy (version 2023.1.2), with visual stimuli viewed through a mirror mounted on the head coil. The AVI and SVA runs supplied participant-specific training data for subsequent decoder updating. Following each task block, participants indicated whether they had been able to perform the condition using one of three responses (“yes”, “not sure”, or “no”).

#### Decoder Construction and Implementation

The initial decoder was trained to distinguish AVI from SVA using compiled fMRI data from both Study #1 and data that was acquired in previous studies conducted by the laboratory using similar AVI–SVA tasks, including Fovet et al. (2022) ^79^. Data from eight pilot participants, collected to optimise the neurofeedback protocol, were also included in the initial decoder. The combined dataset comprised 13,992 labelled functional volumes (8,253 SVA and 5,739 AVI). Functional images were pre-processed using BrainVoyager, including slice-timing correction, motion correction, spatial smoothing with a 6-mm FWHM Gaussian kernel, and high-pass temporal filtering, followed by normalisation to the MNI space. Images were subsequently standardized and resampled to a common image grid using nilearn (version 0.10.4) ^80^. A linear support vector machine (SVM) classifier with L2 regularization was implemented using nilearn’s FREMClassifier. Classification was restricted to a mask defined as the union of task-related activation during AVI and SVA in Study #1 and a default mode network (DMN) template ^81^. The initial classifier achieved a mean classification accuracy of 78.14% using five-fold cross-validation, with functional runs assigned to separate folds. For each Study #2 participant, 168 labelled volumes corresponding to task periods (42 AVI and 126 SVA) acquired during MRI training were pre-processed using the same procedures and added to the training dataset. The classifier was then retrained using the cumulative dataset, including data from the current and all preceding participants. Each participant received neurofeedback using their corresponding updated classifier, which remained fixed throughout both neurofeedback sessions. Across the 20 participant-specific classifiers, mean classification accuracy was 74.57% (SD = 1.91%; range = 72.36–78.14%). Individual classifier accuracies are reported in **Supplementary Table S11**.

For real-time implementation, the classifier weight map was mapped from MNI space to each participant’s native space via SPM12. DICOM volumes were automatically streamed via Siemens BOLD AddIn and processed in an in-house version of OpenNFT (version 1.0.0) ^82^, supporting negative feedback values and additional task conditions. Preprocessing included spatial realignment to a reference image (obtained from the resting-state scan acquired during MRI training), reslicing, and spatial smoothing using a 5-mm FWHM Gaussian kernel, masked to nonzero classifier weights map using SPM12. Signed hyperplane distances were computed per volume and displayed through a NordicNeuroLab hardware using a custom Python script (version 3.8.6).

#### Neurofeedback Sessions

Participants completed six SVA neurofeedback runs across two sessions, alongside counterbalanced meditation neurofeedback runs not included in the present analyses. Each SVA run comprised eight 42 s trials (**Figure 2c**), each consisting of 6 s rest, 30 s regulation, a 1.5 s delay, and 4.5 s feedback. During the first three trials, participants performed AVI and were instructed to minimise the feedback circle, whereas during the remaining five trials they performed SVA and were instructed to maximise it. During regulation, *Imaginez* (“Imagine”) was displayed for AVI and *Chuchotez* (“Subvocalize”) for SVA.

Feedback scores were derived from the signed hyperplane distance, with negative and positive values corresponding to AVI and SVA, respectively. For each trial, the distance was averaged over the final 15 s of regulation to account for the haemodynamic delay and exclude the initial task-engagement period. Feedback scores were clipped to a display range of −0.5 to 1 and linearly mapped to the radius of a circle. Current and previous trial scores were displayed in red and blue, respectively, alongside their numerical values and an arrow indicating the direction of change.

Following each neurofeedback session, participants rated strategy usefulness (1 = very little, 5 = very useful), perceived ease of feedback regulation for each condition (1 = very difficult, 5 = very easy), and their fatigue and concentration (1 = not at all, 5 = extremely).

#### MRI Data Acquisition and Preprocessing

MRI data were acquired using a 3-T Siemens MAGNETOM Vida scanner (software version XA60) equipped with a 64-channel head coil at CHU Lille, Salengro hospital, France.

High-resolution T1-weighted anatomical images were acquired during the MRI training session using a 3D MPRAGE sequence (TR = 2200 ms; TE = 3.36 ms; TI = 995 ms; flip angle = 8°; acquisition voxel size = 1×0.94×1.2 mm³; reconstructed voxel size = 0.47×0.47×0.60 mm³; GRAPPA acceleration factor = 2).

Task-based and neurofeedback functional images were acquired using the same T2*-weighted multiband echo-planar imaging (EPI) sequence (AVI training = 98 volumes; SVA training = 292 volumes; neurofeedback = 230 volumes per run; TR = 1500 ms; TE = 30 ms; flip angle = 82°; acquisition matrix = 120 × 120; voxel size = 2 × 2 × 2 mm³; 72 slices; multiband acceleration factor = 4; in-plane acceleration factor = 2). Offline preprocessing followed Study #1 fMRIPrep and BrainVoyager pipeline.

#### EMG Acquisition and Preprocessing

EMG was recorded from the right *orbicularis oris superior* muscle using a pair of electrodes positioned over the upper lip, with a reference electrode placed on the non-dominant forearm.

During VR training, EMG was recorded using disposable facial electrodes (EL513) connected to an EMG100C module and BIOPAC MP160 system (BIOPAC Systems, Inc.) at 2000 Hz, with a gain of 5000 and a 10–500 Hz band-pass. Recordings were synchronised with the task using event markers sent from Unity and recorded through AcqKnowledge (version 5.0.7). EMG was also recorded throughout all MRI sessions using MRI-compatible carbon-fiber electrodes and non-ferromagnetic cables at 10,000 Hz, with a gain of 500 and a 1–500 Hz band-pass. Recordings were synchronised with the task using event markers sent from PsychoPy (version 2023.1.2) to AcqKnowledge via a USB TTL module.

MRI EMG recordings were down-sampled to 2000 Hz. All recordings were then median-centred and band-pass filtered between 20 and 450 Hz using a fifth-order Butterworth filter. MRI recordings were additionally processed using a comb band-stop filter (Q = 10) to attenuate periodic MRI-related artefacts and their harmonics. The filtered signal was rectified and low-pass filtered at 6 Hz using a second-order Butterworth filter to obtain the EMG envelope.

For each participant and session, an EMG activity threshold was defined as five times the median absolute deviation of the EMG envelope calculated across SVA task periods. A 30 s task or regulation period was classified as showing articulatory activity when at least 40% of its samples exceeded this threshold. SVA periods showing articulatory activity were considered compliant and retained for subsequent analyses (**Figure 2e**).

## Data Analysis

### Classifier-based Neurofeedback Performance

Neurofeedback performance was assessed using hyperplane distance feedback scores from the five SVA trials of each run, excluding trials that did not meet the EMG compliance criterion. Valid trial scores were averaged within each run, retaining runs with at least one valid trial. Early and late performance were defined as the mean of available runs within Runs 1–2 and Runs 5–6, respectively, including only participants with at least one retained run in each phase. Early and late performance were compared using a paired-samples t-test, with Cohen’s d_z_ calculated as the standardised within-participant change.

### Representational Similarity Analysis

Run-level GLMs (matching Study #1) modelled rest, AVI, compliant SVA and non-compliant SVA (as a separate nuisance/invalid regressor) to produce t-maps. Runs with at least three EMG-compliant SVA trials were retained to ensure sufficient data for estimating condition-specific activity patterns. RSA was performed within the same bilateral IFG, SMA, and STG ROIs, with representational dissimilarity between conditions calculated using correlation distance (d = 1 − r). Only AVI–SVA dissimilarity was retained for subsequent analyses.

Early and late dissimilarity were calculated using the same run groupings as for neurofeedback performance, retaining participants with at least one RSA-valid run in each phase. Values were compared separately within each ROI using paired-samples t-tests, with p-values adjusted using the Holm procedure and Cohen’s d_z_ calculated for each comparison.

As a sensitivity analysis, the same RSA procedure and early–late comparison were repeated within the AVI–SVA classifier mask.

### Control Analyses

Given the observed decline in classifier accuracy across participants, we examined whether classifier accuracy correlated with early-to-late changes in hyperplane distance or AVI–SVA representational dissimilarity within each ROI.

We additionally examined whether the increase in AVI–SVA representational dissimilarity could reflect declining signal quality, using mean framewise displacement (FD) as a proxy for motion-related signal quality. Changes in FD across runs were assessed using a linear mixed-effects model with run as a fixed effect and participant-specific random intercepts. Participant-specific FD slopes were then correlated with RSA dissimilarity slopes within each ROI.

Both post-hoc analyses used Pearson correlations, with Holm correction applied separately across the four classifier-accuracy and three FD correlations. Each correlation included the same participants as the corresponding primary analysis (n = 20 for hyperplane distance; n = 18 for RSA).

We also examined the distribution of EMG-based trial exclusions across neurofeedback runs to assess whether differences in task compliance could influence the early-to-late comparisons. Exclusion rates were compared between Early (Runs 1–2) and Late (Runs 5–6) training. Given the observed imbalance, we repeated this comparison after excluding the two participants who accounted for most Early exclusions and performed a sensitivity analysis to assess whether excluding these participants affected the early-to-late hyperplane distance comparison.

### Behavioural and Neural Correlates of Neurofeedback Learning

Exploratory analyses examined the associations between neurofeedback learning and behavioural and neural measures. Learning slopes were estimated via linear regression of run-level neurofeedback scores across the six SVA runs (retaining participants with at least 3 EMG-valid runs).

Associations between neurofeedback learning, and attention or self-reported confidence, were assessed using Pearson correlations. Attention was measured using the TAP phasic alertness index, whereas confidence was calculated from participants’ ratings of SVA strategy usefulness and perceived ease of modulating the feedback circle. Ratings were averaged across the two neurofeedback sessions, and the mean usefulness and ease ratings were summed to obtain each participant’s confidence score.

Additional exploratory analyses examined associations between neurofeedback learning and CAIS, SPQ, LSHS, and fNART scores. Associations were assessed using Pearson correlations, with p-values adjusted using the Holm procedure.

For attention and confidence, participants were also divided into higher- and lower-scoring groups using the sample mean as the threshold. Run-level neurofeedback scores were analysed using separate linear mixed-effects models with run, group, and their interaction as fixed effects, participant-specific random intercepts, and a joint Wald test for the overall interaction.

Neural measures were derived from the pre-neurofeedback MRI training session using the same GLM and RSA procedures described above. GLM-based predictors were defined as the difference in beta estimates between Happy- and Neutral-prosody SVA (*Happy vs. Neutral*), whereas RSA-based predictors were defined as the representational dissimilarity between Happy- and Neutral-prosody SVA. Analyses were performed within the bilateral IFG, SMA, and STG ROIs used above, as well as the bilateral amygdala, which was included given its role in emotional processing ^40^ and defined using the Harvard–Oxford atlas. Associations between each neural predictor and neurofeedback-learning slope were assessed using Pearson correlations within each ROI, with p-values adjusted using the Holm procedure applied separately for GLM- and RSA-based predictors.

As a sensitivity analysis, partial correlations controlling for the goodness of fit (R²) of each participant’s learning-slope regression were also calculated for all behavioural and neural predictors.

## Data availability

The tabulated summary and participant-level data supporting the main analyses of this study are available from the corresponding authors upon reasonable request. The MNI-space weight map of the AVI–SVA decoder will be made publicly available on NeuroVault upon publication.

## Contributions

V.F.: Conceptualization, Methodology, Investigation, Formal analysis, Data curation, Writing - original draft and editing, Visualization. C.B.: Software, Methodology, Writing - Review & Editing. S.S.: Methodology, Software. P.Y.: Software, Writing - Review & Editing. A.M.: Writing - Review & Editing. D.R.: Methodology. Olivier Outteryck: Writing - Review & Editing. P.F.: Writing - Review & Editing. C.L.: Writing - Review & Editing. P.D.: Writing - Review & Editing. P.A.: Conceptualization, Methodology, Writing - Review & Editing, Supervision, Funding Acquisition. R.J.: Conceptualization, Methodology, Writing - Review & Editing, Supervision, Funding Acquisition.

