## Supplementary Information for "Subvocalization as a cognitive strategy for modulating auditory verbal imagery during MVPA neurofeedback"

* Corresponding authors: [valeria.finelli@univ-lille.fr](mailto:valeria.finelli@univ-lille.fr) ; [renaud.jardri@chru-lille.fr](mailto:renaud.jardri@chru-lille.fr)

### **Supplementary Results**

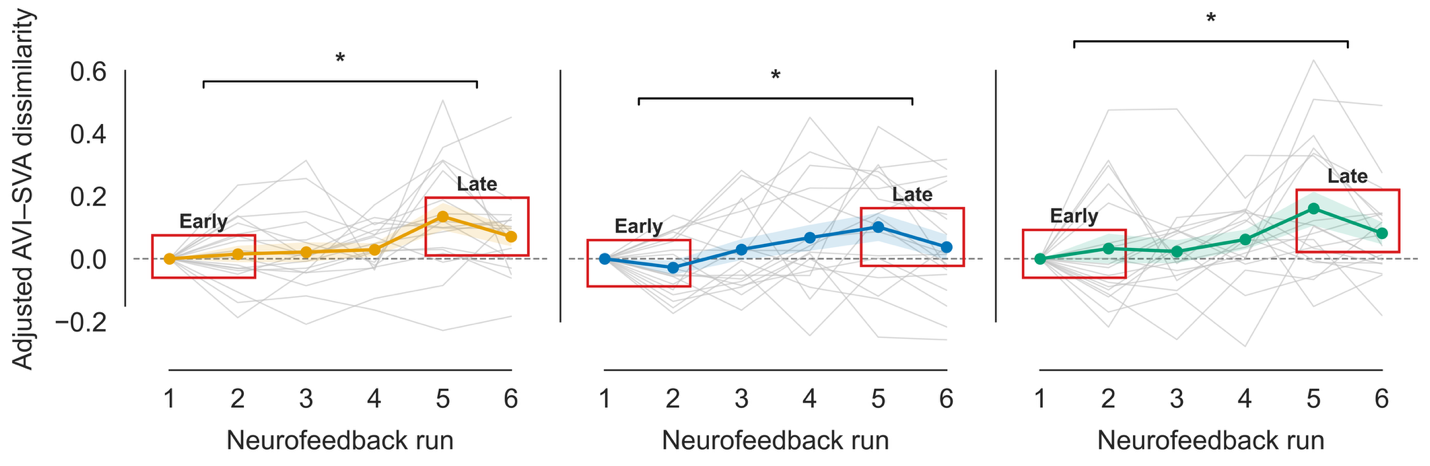

**Supplementary Figure S1. AVI–SVA representational dissimilarity across neurofeedback training in the three regions of interest.** Representational dissimilarity across the six neurofeedback runs in the inferior frontal gyrus (IFG; orange), supplementary motor area (SMA; blue), and superior temporal gyrus (STG; green), from left to right. For visualisation, scores were baseline-adjusted by subtracting each participant's Run 1 score from their scores in all runs. Grey lines show individual participant trajectories, and coloured lines show group means ± SEM. The asterisk indicates a significant Happy vs. Neutral contrast averaged across ROIs (p_Holm_ < .05)

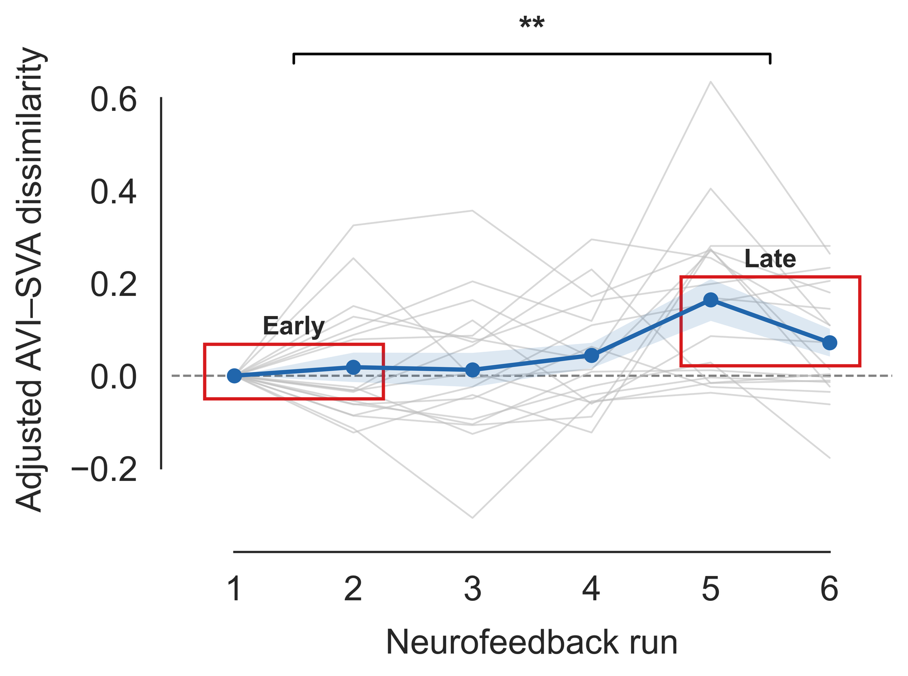

**Supplementary Figure S2. AVI–SVA representational dissimilarity across neurofeedback training within the classifier mask.** Representational dissimilarity across the six neurofeedback runs, calculated within the AVI–SVA classifier mask. For visualisation, scores were baseline-adjusted by subtracting each participant's Run 1 score from their scores in all runs. Grey lines show individual participant trajectories, and the blue line shows the group mean ± SEM. Red boxes indicate the early (Runs 1–2) and late (Runs 5–6) training phases used for statistical comparison. The double asterisk indicates a significant difference in AVI–SVA representational dissimilarity between early (Runs 1–2) and late (Runs 5–6) neurofeedback training (p_uncorr_ < .01).

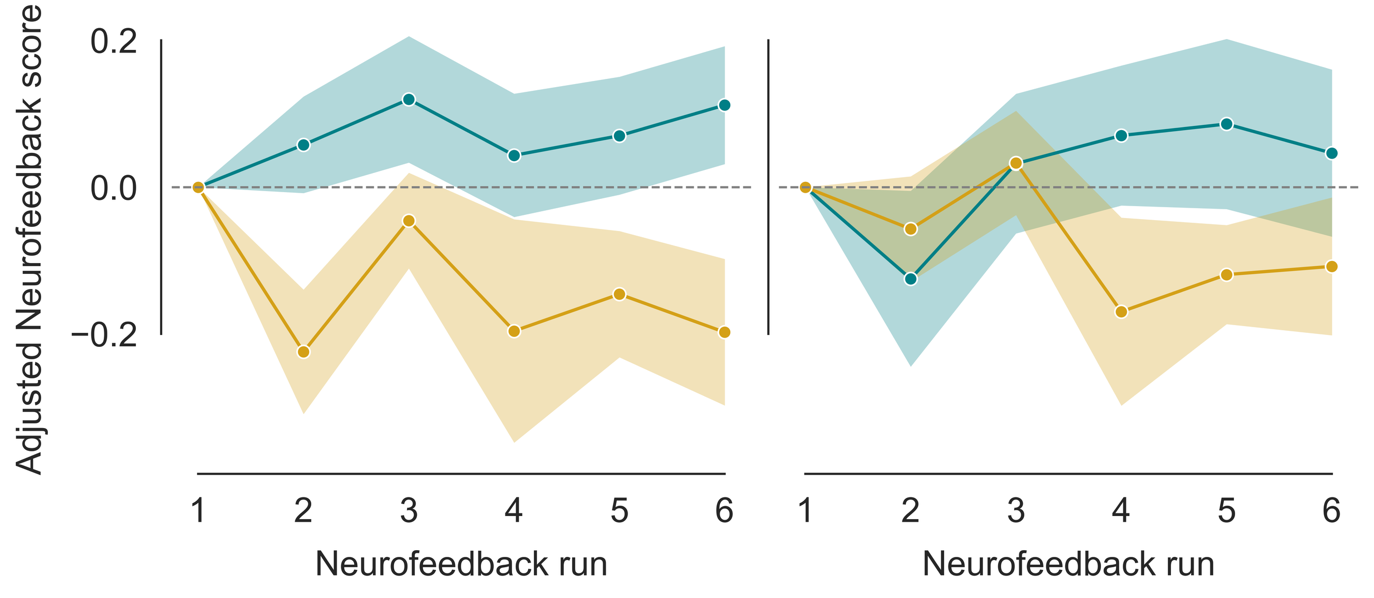

**Supplementary Figure S3. Neurofeedback performance across training according to attentional performance and confidence**. Neurofeedback scores across the six training runs for participants with higher and lower (left) attentional performance and (right) self-reported confidence during neurofeedback. Participants were divided into higher and lower groups using a mean split of their respective scores. For visualisation, scores were baseline-adjusted by subtracting each participant's Run 1 score from their scores in all runs. Lines show group means ± SEM*.*

#### **Supplementary Table S1. Descriptive Statistics for AVI–SVA Representational Dissimilarity.**

| **SVA condition** | **IFG** | **SMA** | **STG** | **Across ROIs** |
| --- | --- | --- | --- | --- |
| Fast | 0.777 (0.228) | 0.772 (0.294) | 0.759 (0.188) | 0.769 (0.185) |
| Slow | 0.736 (0.311) | 0.681 (0.275) | 0.752 (0.269) | 0.723 (0.236) |
| Happy | 0.879 (0.280) | 0.774 (0.222) | 0.899 (0.220) | 0.851 (0.180) |
| Neutral | 0.654 (0.268) | 0.593 (0.217) | 0.587 (0.243) | 0.611 (0.201) |

*Note.* Values are mean (SD). Overall values are based on participant-level averages across ROIs. N = 19.

#### **Supplementary Table S2. Effects of Emotional Prosody, Speech Rate, and ROI on AVI–SVA Representational Dissimilarity.**

| **Effect** | **β** | **SE** | **Test statistic** | **p** | **95% CI** |
| --- | --- | --- | --- | --- | --- |
| Prosody | 0.239 | 0.038 | z = 6.38 | < .001 | [0.166, 0.313] |
| Speech rate | 0.047 | 0.038 | z = 1.24 | .214 | [−0.027, 0.120] |
| ROI | — | — | χ²(2) = 3.36 | .186 | — |
| Prosody × ROI | — | — | χ²(2) = 2.07 | .355 | — |
| Speech rate × ROI | — | — | χ²(2) = 0.83 | .659 | — |

*Note.* β = contrast estimate; SE = standard error; CI = confidence interval; ROI = region of interest. Prosody (Happy vs Neutral) and speech rate (Fast vs Slow) were tested using planned contrasts averaged equally across the IFG, SMA, and STG. ROI and interaction effects were assessed using joint Wald tests. The model included SVA condition, ROI, and their interaction as fixed effects, with participant-specific random intercepts. N = 19.

#### **Supplementary Table S3. Neurofeedback Performance Across Training.**

**A. Run-level descriptive statistics**

| **Run** | **N** | **Mean (SD)** |
| --- | --- | --- |
| 1 | 19 | 0.343 (0.247) |
| 2 | 19 | 0.241 (0.243) |
| 3 | 20 | 0.386 (0.241) |
| 4 | 19 | 0.251 (0.342) |
| 5 | 20 | 0.311 (0.262) |
| 6 | 20 | 0.289 (0.302) |

**B. Early-to-late comparison**

| **N** | **Early**  **M (SD)** | **Late**  **M (SD)** | **Δ M** | **95% CI** | **t** | **df** | **p** | **Cohen's d_z_** |
| --- | --- | --- | --- | --- | --- | --- | --- | --- |
| 20 | 0.313 (0.231) | 0.300 (0.254) | −0.013 | [−0.115, 0.089] | −0.27 | 19 | .793 | −0.06 |

*Note.* Values are based on participant-level neurofeedback scores derived from the AVI–SVA classifier hyperplane distance, following the exclusion of trials that did not meet the EMG-based compliance criterion. In panel A, N indicates the number of participants contributing valid trials to each run. In panel B, early and late performance were calculated as the mean of Runs 1–2 and Runs 5–6, respectively. Mean change was defined as Late − Early. CI = confidence interval; Cohen's dz was calculated from within-participant difference scores. N = 20.

#### **Supplementary Table S4. AVI-SVA Representational Dissimilarity Across Neurofeedback Training.**

**A. Run-level descriptive statistics**

| **ROI** | **Run** | **N** | **Mean (SD)** |
| --- | --- | --- | --- |
| IFG | 1 | 18 | 0.181 (0.128) |
| IFG | 2 | 17 | 0.193 (0.106) |
| IFG | 3 | 18 | 0.199 (0.146) |
| IFG | 4 | 19 | 0.203 (0.105) |
| IFG | 5 | 19 | 0.320 (0.165) |
| IFG | 6 | 20 | 0.248 (0.131) |
| SMA | 1 | 18 | 0.245 (0.139) |
| SMA | 2 | 17 | 0.224 (0.115) |
| SMA | 3 | 18 | 0.274 (0.148) |
| SMA | 4 | 19 | 0.304 (0.162) |
| SMA | 5 | 19 | 0.348 (0.126) |
| SMA | 6 | 20 | 0.279 (0.136) |
| STG | 1 | 18 | 0.255 (0.122) |
| STG | 2 | 17 | 0.295 (0.162) |
| STG | 3 | 18 | 0.284 (0.146) |
| STG | 4 | 19 | 0.313 (0.135) |
| STG | 5 | 19 | 0.430 (0.168) |
| STG | 6 | 20 | 0.346 (0.142) |

**B. Early-to-late comparison**

| **ROI** | **N** | **Early M (SD)** | **Late M (SD)** | **Δ M** | **95% CI** | **t** | **df** | **p_raw_** | **p_Holm_** | **Cohen's d_z_** |
| --- | --- | --- | --- | --- | --- | --- | --- | --- | --- | --- |
| IFG | 18 | 0.188 (0.104) | 0.284 (0.130) | 0.095 | [0.030, 0.161] | 3.08 | 17 | .007 | .020 | 0.73 |
| SMA | 18 | 0.232 (0.118) | 0.319 (0.127) | 0.087 | [0.015, 0.159] | 2.54 | 17 | .021 | .034 | 0.60 |
| STG | 18 | 0.271 (0.107) | 0.376 (0.138) | 0.105 | [0.021, 0.189] | 2.65 | 17 | .017 | .034 | 0.62 |

*Note.* AVI–SVA representational dissimilarity was calculated separately within the inferior frontal gyrus (IFG), supplementary motor area (SMA), and superior temporal gyrus (STG). In section A, N indicates the number of participants contributing valid RSA data to each run following quality control. In section B, early and late dissimilarity were calculated as the mean of available retained runs within Runs 1–2 and Runs 5–6, respectively. Participants were included in the comparison if at least one run was retained in each phase. Mean change was defined as Late − Early. CI = confidence interval; Holm-adjusted p-values account for the three ROI comparisons; Cohen's dz was calculated from within-participant difference scores.

**Supplementary Table S5. Associations Between Classifier Accuracy and Early-to-Late Changes in Neurofeedback Performance.**

| **Outcome** | **N** | **r** | **95% CI** | **p_raw_** | **p_Holm_** |
| --- | --- | --- | --- | --- | --- |
| Hyperplane distance | 20 | 0.183 | [−0.283, 0.578] | .441 | 1.000 |
| RSA — IFG | 18 | 0.129 | [−0.360, 0.562] | .611 | 1.000 |
| RSA — SMA | 18 | 0.423 | [−0.054, 0.743] | .080 | .321 |
| RSA — STG | 18 | 0.076 | [−0.405, 0.524] | .763 | 1.000 |

*Note.* Pearson correlations between classifier accuracy and early-to-late changes in neurofeedback performance. Changes were calculated as Late − Early, with Early corresponding to Runs 1–2 and Late to Runs 5–6. RSA = representational similarity analysis; IFG = inferior frontal gyrus; SMA = supplementary motor area; STG = superior temporal gyrus; CI = confidence interval. Holm-adjusted p-values account for the four correlations.

#### **Supplementary Table S6. Associations Between Changes in Head Motion and RSA Dissimilarity Across Neurofeedback Runs.**

| **ROI** | **N** | **r** | **p_raw_** | **p_Holm_** |
| --- | --- | --- | --- | --- |
| IFG | 18 | 0.373 | .127 | .382 |
| SMA | 18 | −0.199 | .428 | .855 |
| STG | 18 | −0.048 | .849 | .855 |

*Note.* Pearson correlations between individual slopes of mean framewise displacement (FD) and RSA dissimilarity across neurofeedback runs. Slopes were calculated separately for each participant, with RSA slopes estimated for each region of interest. RSA = representational similarity analysis; IFG = inferior frontal gyrus; SMA = supplementary motor area; STG = superior temporal gyrus. Holm-adjusted p-values account for the three correlations.

#### **Supplementary Table S7. EMG-Based Trial Exclusions Across Neurofeedback Runs.**

| **Neurofeedback run** | **Full sample (n = 20)** | **RSA sample (n = 18)** |
| --- | --- | --- |
| Run 1 | 10 (10.0%) | 1 (1.1%) |
| Run 2 | 14 (14.0%) | 5 (5.6%) |
| Run 3 | 11 (11.0%) | 6 (6.7%) |
| Run 4 | 8 (8.0%) | 3 (3.3%) |
| Run 5 | 3 (3.0%) | 3 (3.3%) |
| Run 6 | 4 (4.0%) | 4 (4.4%) |
| Early (Runs 1–2) | 24 (12.0%) | 6 (3.3%) |
| Late (Runs 5–6) | 7 (3.5%) | 7 (3.9%) |

*Note.* Values indicate the number and percentage of SVA trials excluded based on the EMG compliance criterion. Each participant completed six neurofeedback runs, with five SVA trials per run. The full sample includes all participants in the HD analysis, whereas the RSA sample excludes sub-13 and sub-17. Early and Late correspond to Runs 1–2 and Runs 5–6, respectively. Percentages are calculated relative to the total number of expected SVA trials within each run or phase. HD = hyperplane distance; RSA = representational similarity analysis; SVA = subvocalization.

#### **Supplementary Table S8. Correlations Between Questionnaire Scores and Neurofeedback Learning.**

| **Measure** | **N** | **r** | **95% CI** | **p_raw_** | **p_Holm_** |
| --- | --- | --- | --- | --- | --- |
| CAIS | 20 | −0.387 | [−0.708, 0.067] | .092 | .275 |
| SPQ | 20 | −0.009 | [−0.450, 0.435] | .971 | .971 |
| LSHS | 20 | −0.415 | [−0.724, 0.034] | .069 | .275 |
| fNART | 20 | −0.243 | [−0.619, 0.224] | .303 | .605 |

*Note.* Pearson correlations between questionnaire scores and neurofeedback learning slopes (N = 20). Confidence intervals are reported at the 95% level. P-values were adjusted across the four comparisons using the Holm procedure. CAIS = Clarity of Auditory Imagery Scale; SPQ = Schizotypal Personality Questionnaire; LSHS = Launay–Slade Hallucination Scale; fNART = French National Adult Reading Test.

#### **Supplementary Table S9. Associations Between Neural Correlates and Neurofeedback Learning.**

| **Measure** | **ROI** | **N** | **r** | **95% CI** | **p_raw_** | **p_Holm_** |
| --- | --- | --- | --- | --- | --- | --- |
| GLM | AMY | 20 | 0.467 | [0.031, 0.754] | .038 | .151 |
| GLM | IFG | 20 | −0.005 | [−0.447, 0.438] | .983 | 1.000 |
| GLM | SMA | 20 | −0.156 | [−0.560, 0.308] | .511 | 1.000 |
| GLM | STG | 20 | −0.092 | [−0.514, 0.366] | .700 | 1.000 |
| RSA | AMY | 20 | 0.159 | [−0.305, 0.562] | .504 | 1.000 |
| RSA | IFG | 20 | −0.009 | [−0.450, 0.435] | .969 | 1.000 |
| RSA | SMA | 20 | −0.013 | [−0.453, 0.432] | .956 | 1.000 |
| RSA | STG | 20 | −0.289 | [−0.649, 0.176] | .217 | .866 |

*Note.* CI = confidence interval; GLM = general linear model; RSA = representational similarity analysis; IFG = inferior frontal gyrus; SMA = supplementary motor area; STG = superior temporal gyrus; AMY = amygdala. GLM measures represent the Happy − Neutral SVA activation difference, whereas RSA measures represent Happy–Neutral SVA representational dissimilarity. Holm-adjusted p-values were calculated across the four ROIs separately for the GLM and RSA measures.

#### **Supplementary Table S10. Partial Correlations Between Neural Correlates and Neurofeedback Learning.**

| **Measure** | **ROI** | **N** | **r_partial_** | **95% CI** | **p_raw_** | **p_Holm_** |
| --- | --- | --- | --- | --- | --- | --- |
| GLM | AMY | 20 | 0.487 | [0.042, 0.771] | .034 | .138 |
| GLM | IFG | 20 | 0.001 | [−0.454, 0.455] | .998 | 1.000 |
| GLM | SMA | 20 | −0.165 | [−0.576, 0.312] | .498 | 1.000 |
| GLM | STG | 20 | −0.147 | [−0.564, 0.329] | .547 | 1.000 |
| RSA | AMY | 20 | 0.157 | [−0.320, 0.570] | .521 | 1.000 |
| RSA | IFG | 20 | −0.005 | [−0.458, 0.450] | .984 | 1.000 |
| RSA | SMA | 20 | −0.024 | [−0.473, 0.435] | .923 | 1.000 |
| RSA | STG | 20 | −0.280 | [−0.652, 0.199] | .245 | .979 |

*Note.* CI = confidence interval; GLM = general linear model; RSA = representational similarity analysis; IFG = inferior frontal gyrus; SMA = supplementary motor area; STG = superior temporal gyrus; AMY = amygdala. GLM measures represent the Happy − Neutral SVA activation difference, whereas RSA measures represent Happy–Neutral SVA representational dissimilarity. Partial correlations control for the goodness of fit (R²) of each participant's learning-slope regression. 95% CIs were estimated using Fisher's z transformation. Holm-adjusted p-values were calculated across the four ROIs separately for the GLM and RSA measures.

### **Supplementary Methods**

#### **Supplementary Table S11. Classification Accuracy of Participant-Specific SVM Classifiers.**

| **Participant** | **Classification accuracy (%)** |
| --- | --- |
| sub-09 | 78.14 |
| sub-10 | 76.97 |
| sub-11 | 77.50 |
| sub-13 | 76.55 |
| sub-14 | 76.23 |
| sub-15 | 75.80 |
| sub-16 | 75.74 |
| sub-17 | 75.54 |
| sub-18 | 75.20 |
| sub-19 | 74.88 |
| sub-20 | 74.09 |
| sub-21 | 73.37 |
| sub-22 | 73.33 |
| sub-23 | 72.47 |
| sub-24 | 73.03 |
| sub-25 | 72.77 |
| sub-26 | 72.48 |
| sub-27 | 72.54 |
| sub-28 | 72.41 |
| sub-29 | 72.36 |

*Note.* Classification accuracy (%) was obtained using five-fold cross-validation for each participant-specific classifier. N = 20; M = 74.57%; SD = 1.91%; range = 72.36–78.14%.N = 20; M = 74.57%; SD = 1.91%; range = 72.36–78.14%.
